# Translational Post-Fatality Evaluation of Novel CNS Gene Therapy Risk for CAP-002

**DOI:** 10.64898/2026.11.24.768719

**Authors:** Kimberly A. McDowell, Daniel D. Child, David Goertsen, Xiaojing Shi, Sean M. Gross, Jillian L. McKee, Reed Ressler, Janet Winchester, Lesly Sifontes, Sara Weiss, Alberto J. Lopez, Allison Knoll, Melanie Brandabur, Ingo Helbig, Nicholas C. Flytzanis

## Abstract

Adeno-associated virus capsids engineered for receptor-mediated crossing of the blood-brain barrier after intravenous delivery represent a major advance for central nervous system gene therapy, but the first dosing in the CAP-002 clinical trial for STXBP1-related disorders resulted in patient death due to cerebral edema, uncovering a novel safety risk. Investigation of the ADAM15 mechanism mediating CAP-002’s brain tropism supports conservation between non-human primates and humans but that it may activate cellular stress response signaling in endothelial cells while crossing barriers. A subsequent limited macaque case series evaluated doses beyond regulatory toxicology requirements, as the original IND-enabling toxicology studies did not show brain toxicity. In animals dosed at exposures substantially exceeding the clinical dose associated with the fatal CAP-002 event and in the absence of prophylactic corticosteroids, magnetic resonance imaging revealed focal cerebral edema and neuropathological review identified signs of vascular fragility corroborating the clinical case study. This finding supports the development of novel safety paradigms for intravenously administered brain-targeting vectors. Given that another engineered capsid with an ADAM15-independent mechanism did not produce acute brain toxicity up to 2.5×10^14^ vg/kg in non-human primates, the extent to which these observations generalize to other blood-brain barrier-crossing capsids remains unclear.

## Introduction

Adeno-associated virus (AAV) has emerged over the past three decades as one of the most clinically validated vectors for in vivo gene therapy, offering durable, disease-modifying benefit from a single administration, as demonstrated by therapies such as Zolgensma and Elevidys.^1, 2^ For central nervous system (CNS) diseases, AAV’s therapeutic reach has been constrained by the blood-brain barrier (BBB), historically requiring invasive intraparenchymal, intrathecal, or intracerebroventricular administration. Over the past decade, academic and industry groups have pursued AAV capsid engineering to enable BBB crossing after simple intravenous (IV) delivery. Early capsids selected by directed evolution in mice achieved strong BBB penetrance in specific inbred strains, but this activity proved species-restricted and failed to translate to non-human primates (NHPs).^3, 4^ This gap motivated two complementary strategies: directed evolution performed directly in NHPs to identify capsids with improved brain-wide transduction and reduced liver tropism,^5, 6^ and rational, receptor-targeted design engineering of capsids to bind BBB transcytosis receptors such as TfR1.^7^ Capsida Biotherapeutics’ CAP-002, engineered to cross the BBB via IV delivery, was the first clinical application of this capsid class, entering the Phase 1/2a SYNRGY trial for STXBP1-related disorders (STXBP1-RD) in 2025.^8, 9^

CAP-002 utilizes R5.57, an engineered AAV9 variant identified and characterized through capsid engineering campaigns performed directly in NHPs. R5.57 engages ADAM15 (a disintegrin and metalloproteinase domain-containing protein 15), a protein highly conserved between NHP and human, as its primary receptor for BBB transcytosis. In IND-enabling studies, R5.57/CAP-002 was characterized up to the no-observed-adverse-effect level (NOAEL) of 7.4×10^13^ vg/kg in NHPs, where it efficiently crossed the BBB and distributed and expressed broadly across the brain with no adverse findings.^10^ Following established clinical trial practices in gene therapy, these studies were conducted with use of prophylactic immunosuppression.^11^ The first-in-human clinical dose of 3.8×10^13^ vg/kg was selected by integrating the NHP safety data with preclinical pharmacology in a mouse model of STXBP1-RD, which indicated this dose could achieve levels of STXBP1 expected to provide direct clinical benefit.

The first patient dosed with CAP-002 died approximately 65 hours after administration due to cerebral edema, despite receiving dexamethasone prior to and following dosing as part of the trial’s immunosuppression regimen. The clinical course, imaging, and postmortem neuropathology were consistent with a primary, rapidly progressive brain injury driven by increased intracranial pressure, a pattern not previously reported as an AAV gene therapy safety signal. An investigation of tissues collected at autopsy revealed vascular injury with selective vulnerability in postcapillary venules leading to vascular leak and cerebral edema.^10^ In contrast, prior serious adverse events in other AAV trials have involved hepatotoxicity, thrombotic microangiopathy (TMA), cytokine-driven syndromes, and peripheral (dorsal root ganglion) neurotoxicity.^12, 13^ Our investigation into this novel cerebral edema phenotype focused on two areas of non-clinical work: (1) further characterizing R5.57’s mechanism of action, its effect on the BBB, and the translatability of this mechanism across species, and (2) attempting to recreate the clinical event in NHPs.

R5.57’s interaction with NHP and human ADAM15 was found to be conserved: R5.57 shows similar avidity for both orthologs, with sequence differences confined to regions outside the putative binding interface in the metalloproteinase domain, and overexpression of either ortholog produced comparable increases in transduction in vitro and BBB crossing in mice engineered to express each species’ receptor in brain endothelial cells. R5.57 transduction of primary human brain endothelial cells activated cellular stress pathways, including upregulation of the p53 pathway and downregulation of E2F target genes, consistent with prior reports of AAV-induced, p53-dependent DNA damage responses in transduced cells and with AAV-induced endothelial injury described in the liver at high systemic doses.^14–16^

To assess a translational explanation for the fatal clinical event and potential ability to model this toxicity nonclinically, an additional NHP case study used doses higher than IND-enabling work and incorporated MRI for maximal sensitivity to detect potential neuroimaging findings, such as cerebral edema. Prophylactic dexamethasone, used in prior CAP-002 NHP studies and the clinical trial’s immunosuppression regimen, was omitted. At 1×10^14^ vg/kg, R5.57 produced focal cerebral edema on MRI by day 3, and the animal was euthanized that same day following hypothermia and a tonic-clonic seizure. At 1.8×10^14^ vg/kg, an animal died approximately 44 hours after dosing, with postmortem MRI revealing diffuse cerebral edema. We observed histological evidence of vascular fragility that was dose-dependent and aligned with the severity of the clinical observations seen in the dosed animals. Thus, although prior IND-enabling NHP studies had not identified CNS-related toxicity, our study suggests that the risk associated with R5.57 could potentially be modeled in NHPs at doses approximately 2.5-5-fold higher than the clinical dose without prophylactic immunosuppression, laying the groundwork for exploring future clinical risk of this type. Importantly, whether this toxicity is a class effect or ADAM15-specific remains open since animals dosed up to 2.5×10^14^ vg/kg with another engineered AAV that utilizes a different receptor for crossing the BBB did not exhibit CNS toxicity.

## Results

### Phase 1/2a Gene Therapy Clinical Trial for STXBP1-RD – Fatal event in First Participant

Capsida received FDA approval in April 2025 for a Phase 1/2a, open-label, multi-center, dose-escalation trial assessing safety, tolerability, and efficacy of a single CAP-002 dose in pediatric (≥18 months to <8 years) patients with STXBP1-RD. The first three participants were planned to sequentially receive a single IV infusion of CAP-002 at 3.8×10^13^ vg/kg, the lower of the two protocol doses. Screening began in July 2025, and the first enrolled participant with STXBP1-RD dosed in September 2025. Detailed clinical findings from the first-in-human study, including the patient’s presentation, clinical course, laboratory and imaging data, and outcome, are reported separately.^10^

### Engineering of R5.57 and Identification of ADAM15

The R5.57 capsid was identified through two engineered library screens in NHPs. AAV9-based variants first underwent DNA-based screening, selecting top performers with high brain and low liver DNA enrichment relative to parent AAV9; these were re-diversified and screened at the RNA level, yielding a family of capsids with similar sequence and performance (R5-series) and ultimately R5.57 as the CAP-002 development candidate.^17^ R5.57 contains one amino acid substitution and a 7-amino-acid insertion in the VIII loop beginning at residue 588 (sequence: TRNGEVFI).

Initial efforts to identify the receptor used by R5-series capsid variants, using a Retrogenix binding-based assay, revealed peptidase inhibitor 16 (PI-16) as a novel binding partner. Although initial ELISA-based and pull-down methods supported R5.57-PI-16 binding, a more sensitive Retrogenix screening assay capable of identifying novel binding partners and test article internalization (transduction) detected significant, specific transducing interactions only with ADAM15, CD86, and cerebellin-1 (CBLN1; **Table S1**). This result was verified by assessing the transduction profile of R5.57 in CHO-K1 cells overexpressing each identified receptor, confirming that only ADAM15 produced a significant, dose-dependent increase in R5.57 transduction relative to the AAVR positive control (**Figure S1A**). Finally, siRNA knockdown of ADAM15 expression in HEK293T cells correspondingly reduced R5.57 transduction (**Figure S1B**).

With multiple in vitro experiments showing ADAM15-mediated transduction of R5.57, this mechanism was next tested in vivo using C57BL/6N mice genetically engineered to have exons 1-17 of murine ADAM15 replaced by the human ortholog (ADAM15KI). Mice received a single IV (retro-orbital) injection of R5.57 at one of three doses, 2.5×10^10^, 1×10^11^, or 4×10^11^ vg/mouse, while wild-type C57BL/6N mice received R5.57 at 4×10^11^ vg/mouse as a control.

All animals survived the 21-day study period with normal clinical observations and weight gain and no significant necropsy findings. Analysis of brain tissue 3 weeks after AAV administration showed a dose-dependent increase in both RNA and protein expression in ADAM15KI mice relative to WT mice (**Figure 1**), supporting the capsid’s ability to safely and efficiently utilize the human receptor to cross the mouse BBB.

**Figure 1.**
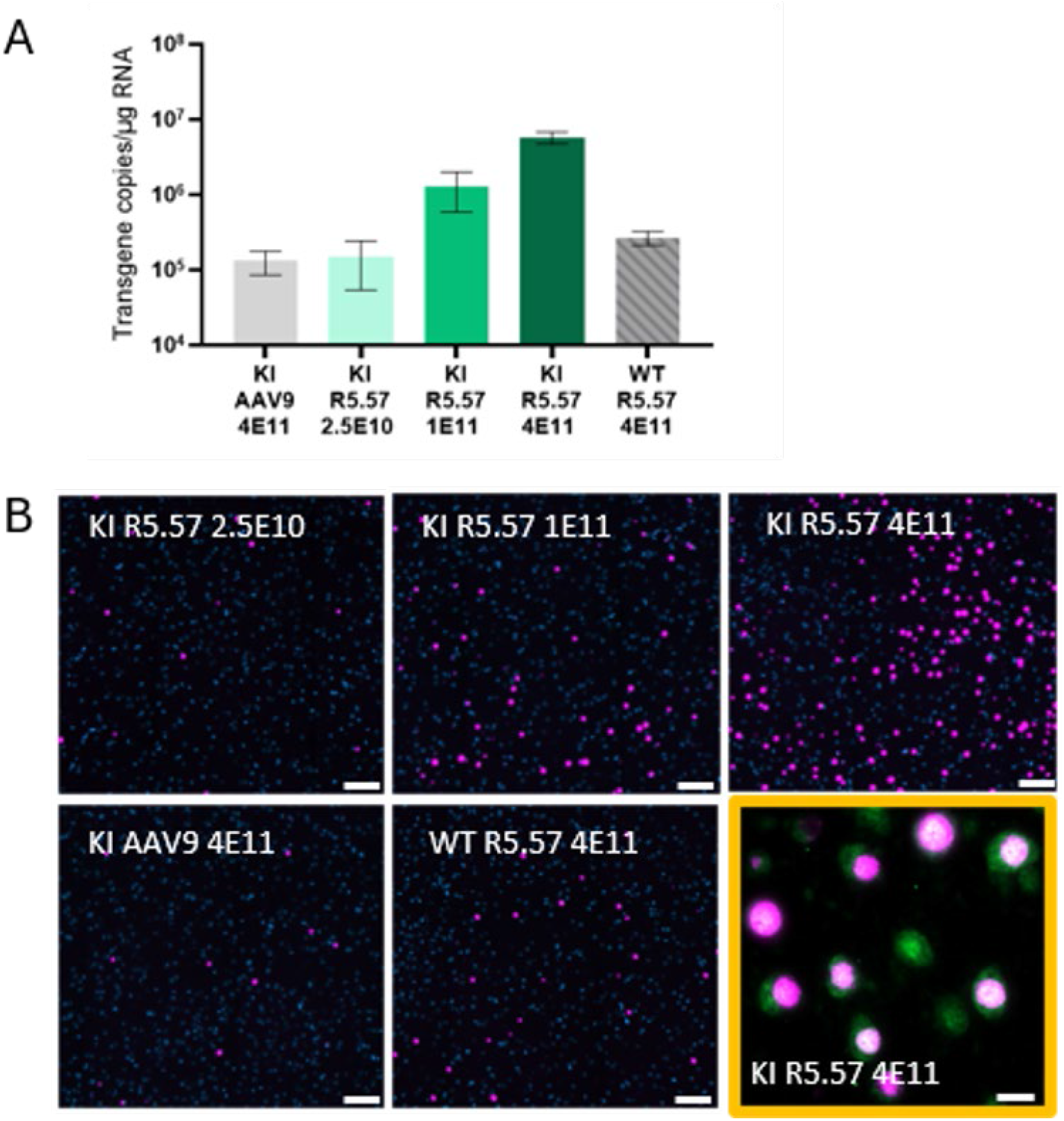
Dose-dependent R5.57 transduction of the brains of ADAM15KI mice. ADAM15KI (KI) mice (n=4 per group) received a single retro-orbital injection of R5.57 packaging a H2B-HA reporter cargo at a dose of 2.5×10¹⁰, 1×10¹¹, or 4×10¹¹ vg/mouse. As a control, WT C57BL/6N mice were administered R5.57 at a dose of 4×10¹¹ vg/mouse. Three weeks after AAV administration, brain samples were collected for analysis of transgene expression via qPCR (**A**) and transduction profile via histology using an anti-HA tag antibody (**B**). Transgene expression data are shown as the mean ± standard deviation. Examples of the transduction profile in the thalamus from a single animal per group are shown (DAPI = blue; HA = magenta; scale bar = 100 μm; Orange Box: HA = magenta, NeuN = green; scale bar = 20 μm).

### ADAM15-Mediated Transport Conserved Across Humans and NHPs

ADAM15 shares 97% protein sequence homology between macaques and humans. To characterize the translatability of ADAM15-R5.57 interactions, human and macaque ADAM15 homologs were overexpressed in CHO-K1 cells which were then transduced with increasing R5.57-GFP doses, showing a similar dose-response when utilizing the two species’ receptors (**Figure 2A**).

**Figure 2.**
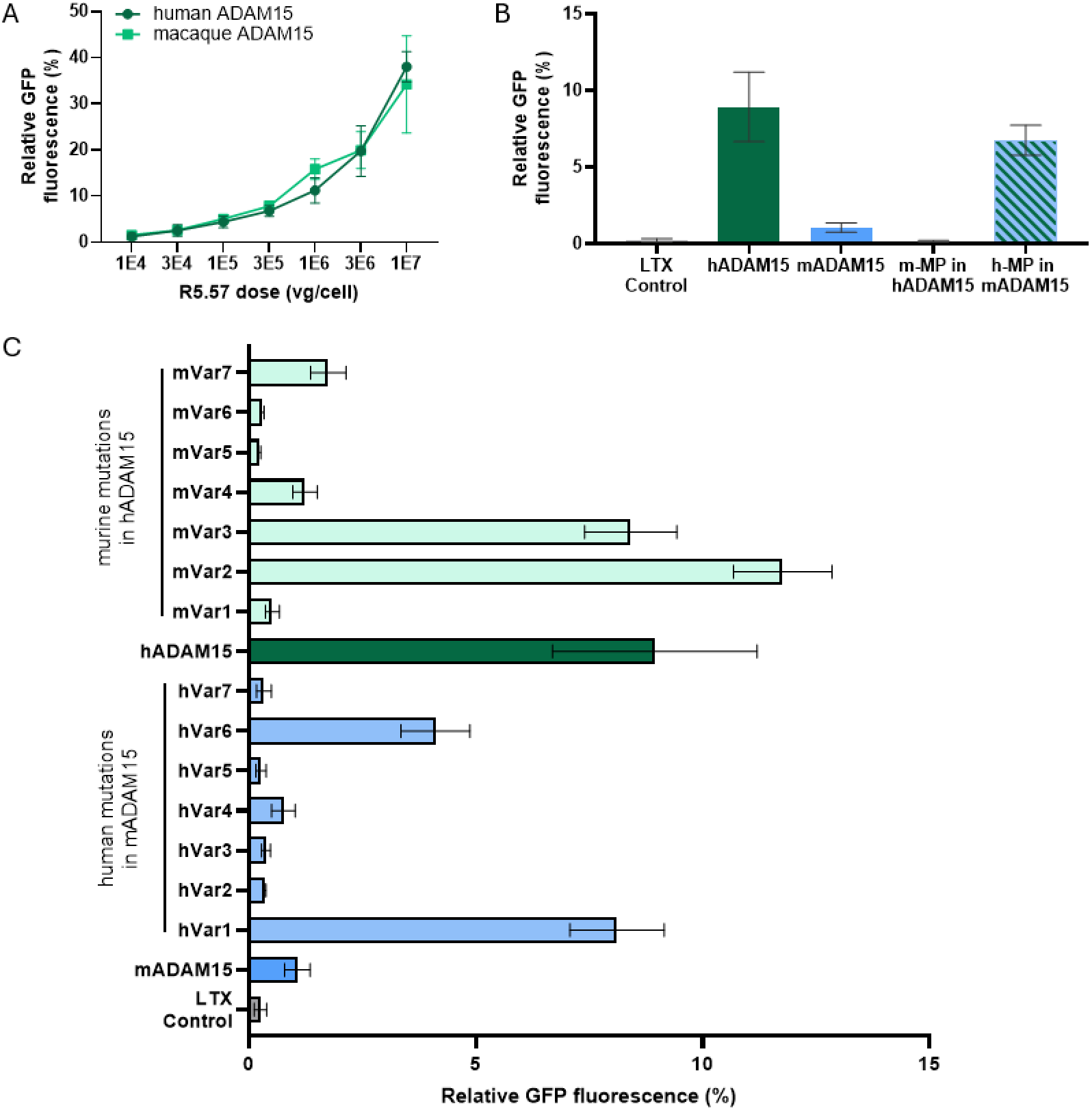
In vitro assessment of ADAM15-R5.57 translatability between humans and NHPs. (**A**) CHO-K1 cells were reverse transfected with either human or cynomolgus macaque ADAM15 and then transduced with varying doses of R5.57-GFP. The relative GFP fluorescence (%) was measured 48 hours after transduction. Data from three replicates per condition are shown as the mean ± standard deviation. (**B**) and (**C**) CHO-K1 cells were reverse transfected with human (h) or murine (m) isoforms of ADAM15 or mutation variants and then transduced with R5.57-GFP at a dose of 3E5 vg/cell. The relative GFP fluorescence (%) was measured 48 hours after transduction. Cells subjected to lipofectamine, but no plasmid DNA, were used as a negative control (LTX control). Data from three replicates per condition are shown as the mean ± standard deviation. The specific mutations used for each variant are provided in Supplemental Table 2.

While ADAM15 shows high sequence homology between macaques and humans, the sequence is poorly conserved in mice; this species difference was exploited to map the putative R5.57-ADAM15 binding interface and assess conservation of the implicated residues between human and NHP sequences (variant sequences: **Table S2**). First, eight chimeric human/murine ADAM15 variants were tested in a CHO-K1 transduction assay. Replacing residues 211-408 of murine ADAM15 with the human sequence enabled R5.57 infectivity, while replacing residues 212-409 of human ADAM15 with the murine sequence disrupted it, demonstrating that the metalloproteinase (MP) domain is necessary and sufficient for binding (**Figure 2B**). Fourteen additional MP-domain variants (7 mutation sets each on murine and human backgrounds) were then designed and tested to localize specific residues involved in binding: human mutations AA268, AA269, AA271, AA280, AA282, AA286, AA290, and AA291 conferred binding when introduced into murine ADAM15, while the corresponding murine residues dramatically reduced human ADAM15 binding to R5.57 (**Figure 2C**). These binding-critical residues are conserved across cynomolgus macaque and human ADAM15; however, these residues may not be the only ones involved in the binding interaction. Lastly, the approach used does not enable determination of whether these residues stabilize a binding interaction with other conserved residues of ADAM15 or the murine residues sterically block binding of another site.

AAV displays many copies of the receptor-binding site on one capsid, allowing a single capsid to engage multiple receptors on the cell surface, such that cell-surface binding is multivalent rather than a simple one-to-one interaction. Cross-species binding was therefore assessed to determine whether R5.57 engages human and cynomolgus macaque ADAM15 comparably. Bio-Layer Interferometry (BLI) was used to assess the binding profiles of R5.57 (analyte) to ADAM15 (ligand) across species at two ligand densities. Results showed that apparent *K*_D_ increased as ligand capture level decreased, consistent with ligand density-dependent avidity. R5.57 showed a similar density-dependent binding profile across species, with apparent *K*_D_ values differing by approximately 2.2-fold at both ligand densities, supporting comparable engagement of human and cynomolgus macaque ADAM15. Apparent *K*_D_ values were derived using a 1:1 Langmuir model and are interpreted comparatively given the multivalent interaction (**Figure S2**).

To further assess whether R5.57 utilizes macaque versus human ADAM15 differently to cross the BBB in vivo, R5.57 performance was determined in mice expressing either the human or NHP homolog of ADAM15 in the brain endothelium. BALB/c mice first received the human or macaque form of ADAM15 packaged in a systemically delivered, endothelial-targeting AAV2-derived capsid (BR1),^18^ enabling receptor expression selectively in brain endothelial cells; three weeks later, mice received R5.57 carrying an H2B-HA reporter cargo. A control group assessed baseline R5.57 transduction in the absence of receptor delivery. Mice expressing macaque or human ADAM15 showed brain RNA values for the R5.57-H2B cargo several-fold higher than R5.57 without exogenous ADAM15 delivery (**Figure 3A**), and among animals exhibiting a differential RNA response, robust and primarily neuronal transduction was observed across both species’ ADAM15, indicating the human homolog did not confer additional endothelial enrichment relative to macaque ADAM15 (**Figure 3B and 3C**).

**Figure 3.**
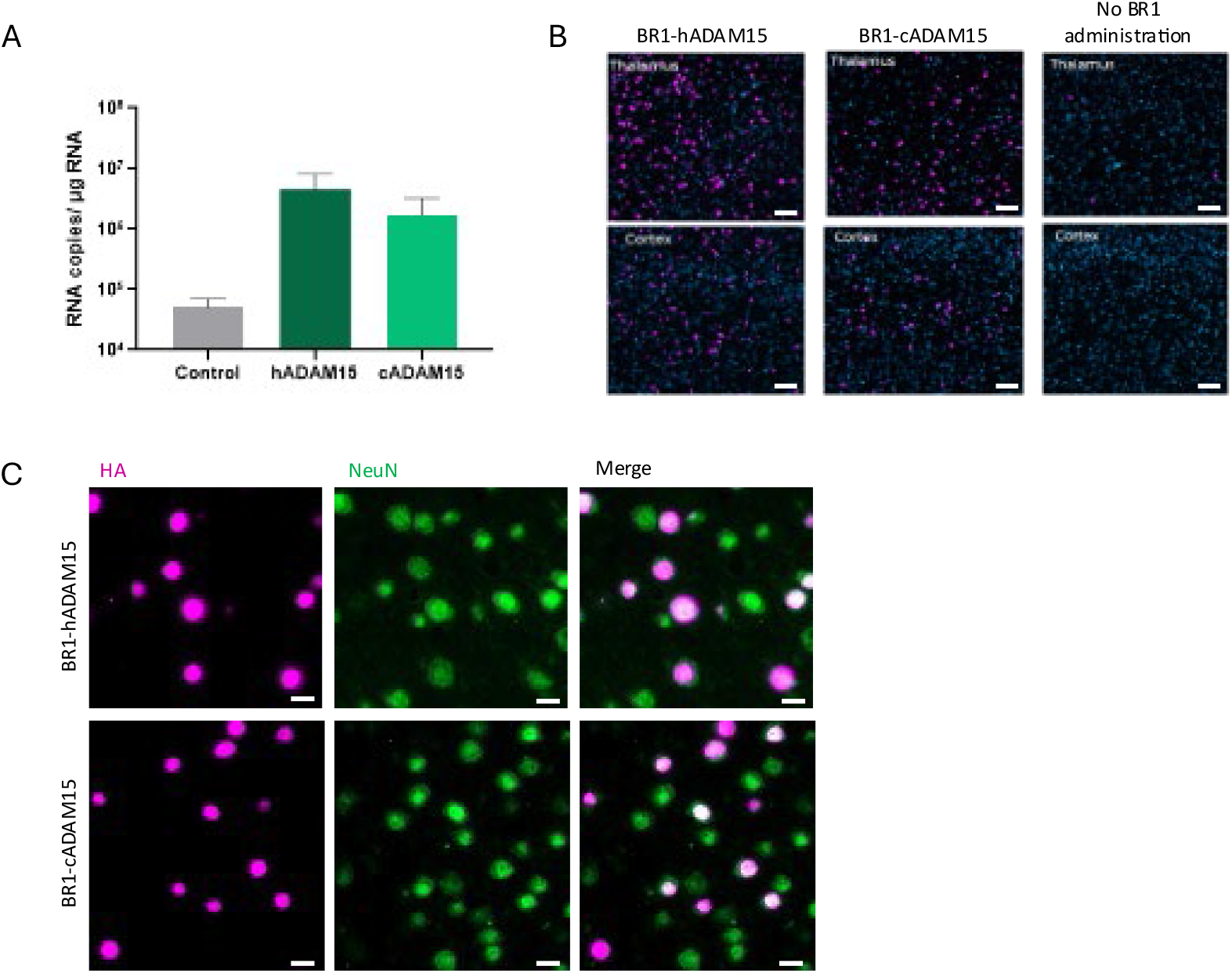
Assessment of R5.57 transduction in mice overexpressing human or cynomolgus macaque ADAM15 isoforms in brain endothelial cells. Two test articles were systemically administered to Balb/c mice (n=4 per group) 21 days apart. The first test article consisted of BR1 packaging either the human or cynomolgus macaque ADAM15 homologs (BR1-hADAM15 and BR1-cADAM15, respectively). The second test article consisted of R5.57 carrying a H2B-HA reporter cargo. One group of mice received only R5.57 to assess baseline transduction in the absence of receptor delivery (Control). Three weeks after the administration of R5.57, brain samples were collected for analysis of transgene expression via qPCR (**A**) and transduction profile via histology using an anti-HA tag antibody (**B**) and NeuN as a neuronal marker (**C**). Transgene expression data are shown as the mean ± standard deviation. Representative examples of the transduction profile in the thalamus and cortex from a single animal per group are shown (DAPI = blue; HA = magenta; NeuN = green; scale bar in panel B = 100 μm; scale bar in panel C = 20 μm).

### Gene Expression in Primary Human Brain Endothelial Cells

To identify the potential impact of AAV on endothelial cell function, multiple vectors varying in cargo content were used to dose primary human brain endothelial cells, followed by RNA isolation and bulk RNA sequencing. R5.57 and AAV9 capsids containing a ssDNA cargo under the CAG promoter (full expression) were compared against the same capsids under an enhanced hSyn1 promoter (expected to yield lower endothelial expression) and a stuffer promoter (no expression expected). Capsids without any ssDNA cargo (empty capsids) were used to isolate the impact of receptor engagement from the subsequent steps of transduction.

Quantification of differentially expressed genes (DEGs) relative to the null control showed that R5.57 without a cargo (empty capsid) produced 0 DEGs at a log2 threshold of 0.585 and adjusted p-value of 0.05, suggesting that utilization of ADAM15 by R5.57 alone, without subsequent transduction, results in minimal transcriptional response. Transcriptional analyses of R5.57 vectors containing cargo indicated a broader impact on expression, with 287 DEGs under the CAG promoter and 185 DEGs under the enhanced hSyn1 promoter (**Figure 4A**).

**Figure 4.**
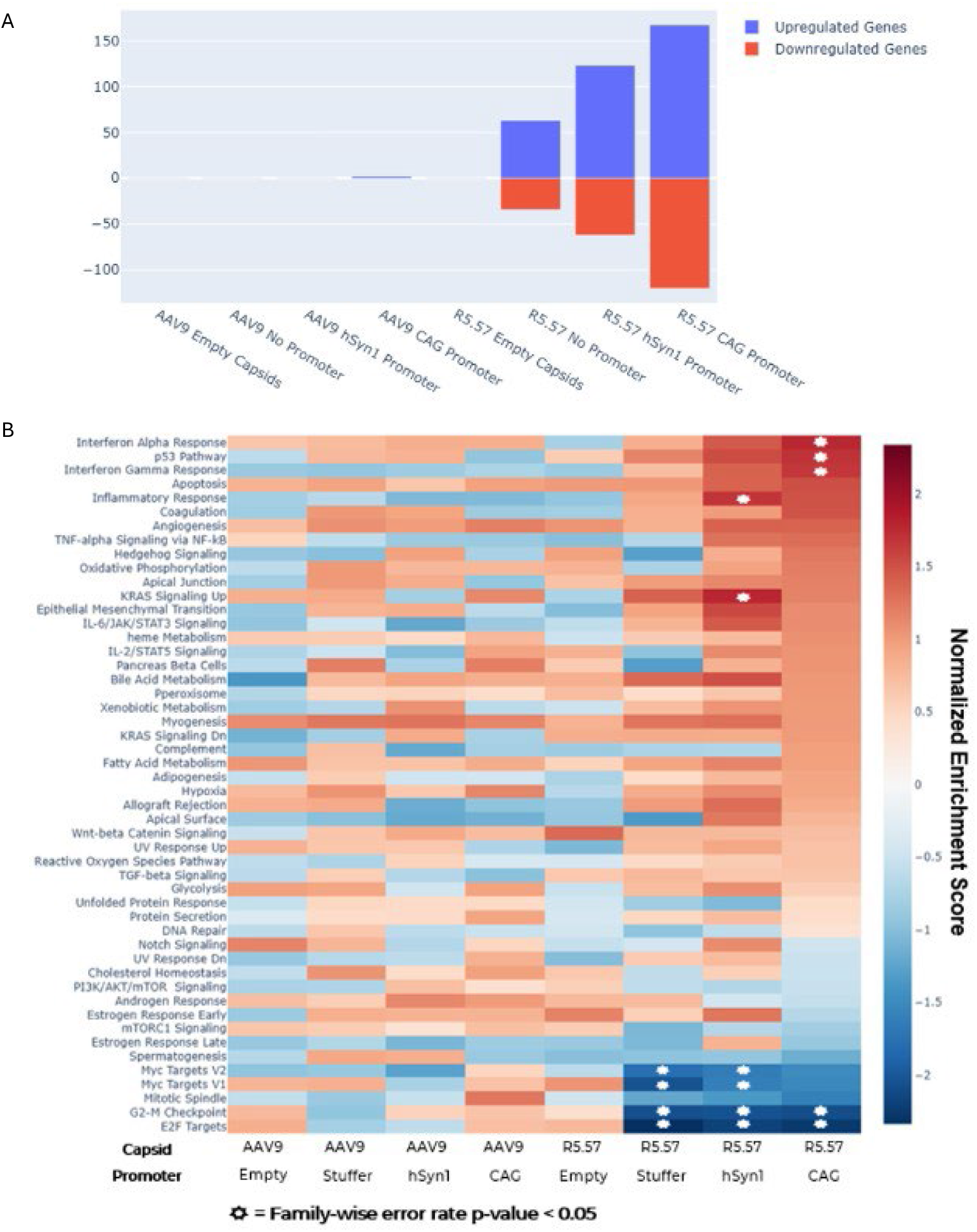
Transcriptomic analysis of primary human brain endothelial cells after AAV exposure. Cells were transduced with AAV9 or R5.57 carrying either no ssDNA cargo (empty), a sequence in which no expression is expected (stuffer), or a tool cargo under a CAG or enhanced hSyn1 promoter at a multiplicity of infection (MOI) of 1E6 vg/cell. Cells were collected 48 hours post-dosing, followed by RNA isolation and bulk RNA sequencing. (**A**) The number of differentially expressed genes in comparison to untransduced cells are reported as genes with an absolute value of log2(Fold Change) > 0.585, equivalent to a 1.5-fold difference, and padj < 0.05, where padj is the p-value corrected for multiple testing using the Benjamini–Hochberg (BH) method. (**B**) Functional enrichment compared to untransduced cells for capsid and cargo combinations was determined by gene set enrichment analysis using gseapy (v1.1.10) and the Molecular Signatures Database (MSigDB) Hallmark Gene Set from 2020, with 1000 permutations.

Hallmark pathway enrichment analysis relative to untransduced cells showed no enriched gene sets for any AAV9 condition (empty, Stuff, hSyn1, or CAG) or for the R5.57 empty capsid. R5.57-CAG showed significant upregulation of the p53 pathway, Interferon Alpha Response, and Interferon Gamma Response, and downregulation of E2F Targets and G2-M Checkpoint. R5.57-hSyn1 showed significant upregulation of KRAS Signaling Up and Inflammatory Response, and downregulation of E2F Targets, G2-M Checkpoint, Myc Targets V1, and Myc Targets V2. R5.57-Stuffer showed no significant upregulated pathways but the same downregulation pattern (E2F Targets, G2-M Checkpoint, Myc Targets V1/V2) (**Figure 4B**), suggesting that transduction of endothelial cells by genome-containing R5.57 capsids produces a specific stress response signature.

### Assessment of Acute CNS Adverse Events After Systemic Gene Therapy in NHPs

As previous NHP studies at up to 7.4×10^13^ vg/kg with prophylactic dexamethasone showed no adverse events,^10^ and despite evidence supporting cross-species translatability of ADAM15-mediated R5.57 transduction, a new limited case study was designed to test CAP-002 up to a maximal feasible dose to address whether unknown biological factors might require dose-scaling considerations for clinical dose selection beyond regulatory requirements of IND-enabling studies.

AAV9 neutralizing antibody (nAb)-negative cynomolgus macaques received a single IV dose (Day 0) of CAP-002 at 1×10^14^ vg/kg, CAP-002 at 1.8×10^14^ vg/kg, R5.57 packaging a tool cargo under a CMV enhancer-hSyn1 promoter (R5.57-SYN) at 1×10^14^ vg/kg, or R1.1.7 (a CNS-targeted, AAV9-derived, ADAM15-independent capsid) packaging a tool cargo under a CMV enhancer-hSyn1 promoter (R1.1.7-SYN) at 2.5×10^14^ vg/kg (n=1/group). All animals had normal baseline brain MRI confirmed by a board-certified radiologist. Planned in-life analyses included body temperature monitoring daily for the first week, and blood collection on Days 1, 2, 4, and 7 for clinical chemistry, hematology, coagulation, cytokines, and complement. No prophylactic immunosuppression was given.

A CAP-002 dose of 1.8×10^14^ vg/kg was the maximal feasible dose, corresponding to 5x the human dose that resulted in fatal brain edema. Normal body temperature of the NHP was noted the day after dosing with no other clinical observation, but on the morning of Day 2 (∼44 hours after CAP-002 administration) the animal was found deceased. Post-mortem brain MRI revealed diffuse cerebral edema (**Figure S3**). The NHP dosed with CAP-002 at 1×10^14^ vg/kg had normal temperature and no notable clinical observations throughout 7 days. This dose equates to ∼2.5x the corresponding human dose resulting in fatality. For this animal, brain MRI was normal on Day 1; on Day 3, focal edema appeared as an equivocal bilateral hippocampal body T2 change and mild central cord T2 change, without corresponding clinical signs (**Figure 5A and B**). The NHP dosed with R5.57-SYN at 1×10^14^ vg/kg showed a normal body temperature until Day 3, when a drop toward hypothermia (95.9°F; normal range 98.6-103.1°F) was detected. Brain MRI was normal on Day 1; on Day 3, focal edema appeared as a mild bilateral hippocampal body T2 signal change and a moderate central cord T2 signal change (**Figure 5C and D**). A slow recovery from anesthesia after the Day 3 MRI was observed, during which the animal was reported to have a tonic-clonic seizure. Given the drop in body temperature and seizure, the animal was euthanized that day. To address whether the observed acute CNS effects were R5.57/ADAM15-dependent, a novel AAV9 derived capsid, R1.1.7, was utilized. This capsid has separately been confirmed to use the RECK (reversion-inducing-cysteine-rich protein with Kazal motifs) protein to cross the BBB and has no identified interaction with ADAM15 (data not shown). An NHP dosed with R1.1.7-SYN at a maximal feasible dose of 2.5×10^14^ vg/kg showed no acute CNS-related clinical observations or brain MRI changes on day 1 or 3 (**Figure 5E and F**).

**Figure 5.**
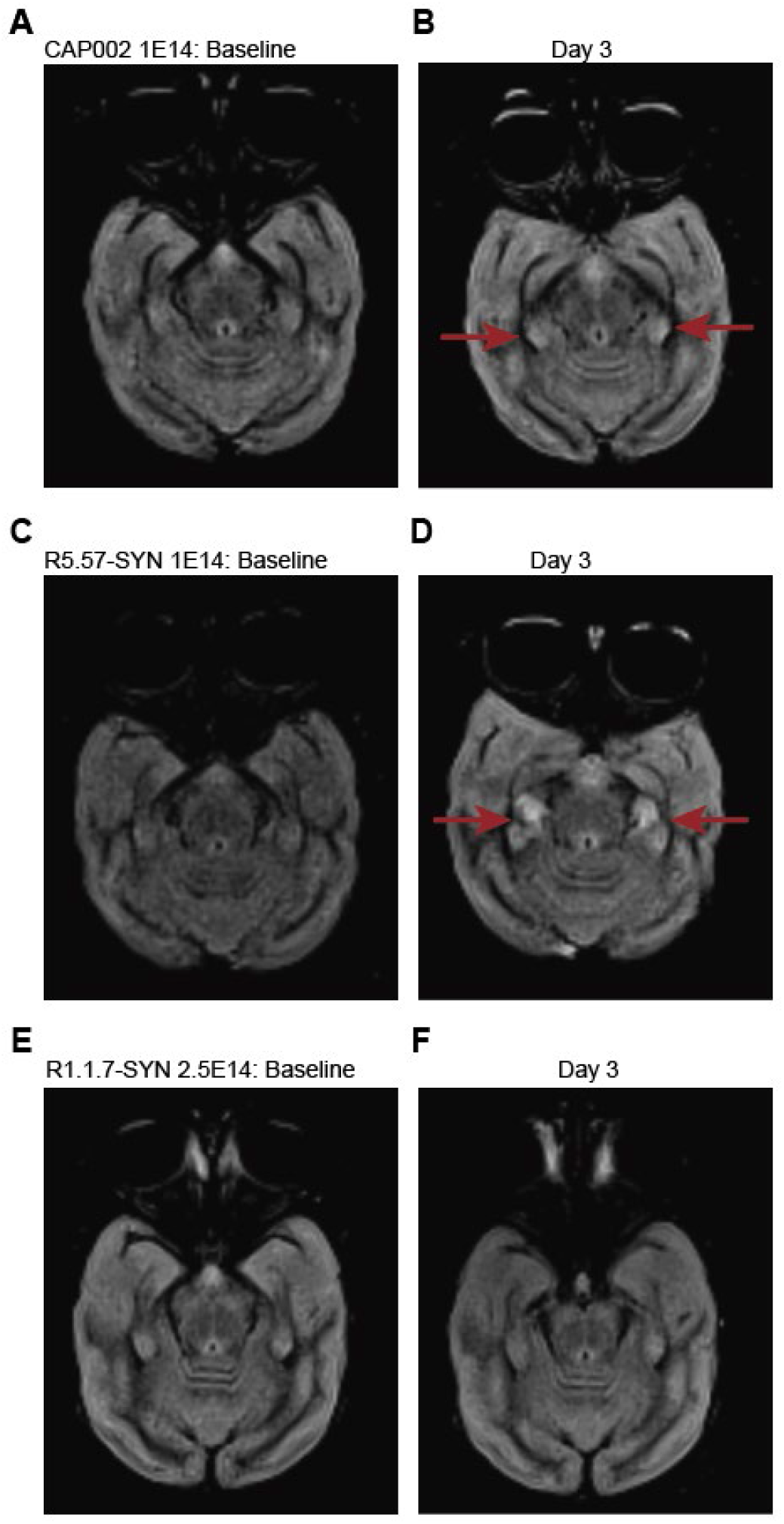
Hippocampal signal changes suggestive of edema following R5.57 administration in NHP. Axial T2-weighted fluid-attenuated inversion recovery (FLAIR) images obtained at baseline (**A**, **C**, **E**) and on day 3 (**B**, **D**, **F**) following administration of CAP-002 (**A**, **B**), R5.57-SYN (**C**, **D**) or R1.1.7-SYN (**E**, **F**). Red arrows indicate bilateral hippocampal body signal changes on day 3, interpreted as equivocal in the CAP-002 NHP and mild in the R5.57-SYN NHP, suggestive of edema relative to baseline. No abnormal changes were observed in the R1.1.7-SYN animal.

Serum cytokine/complement analysis of R5.57-dosed animals showed mild, transient, cytokine elevations with no evidence of complement activation, suggesting minimal involvement of a systemic inflammatory response with the CNS-driven outcome of R5.57-dosed animals. Full bloodwork metrics are provided in **Table S3**. Necropsy samples were analyzed via ddPCR for vector DNA and transgene RNA across organs (**Table 1**); since this case study included only a single animal at a given test article or dose, comparisons are qualitative. As suggested in the literature, biodistribution during the first week was highly dynamic.^19^ Major organs showed high vector DNA levels in the CAP-002 1.8×10^14^ vg/kg NHP euthanized at the earliest timepoint, declining in the lower dose animals euthanized at later timepoints. Conversely, brain transgene expression was highest in the CAP-002 1×10^14^ vg/kg NHP taken down at the latest timepoint, while expression in other organs was lower. Of note, endothelial versus other cell type distribution cannot be determined from these data.

**Table 1.** Biodistribution in major organs following CAP-002 or R5.57-SYN administration in NHPs.

|  | **Vector Copy Number (vg/dg)** |  |  | **Transcript Copy Number (copies/µg RNA)** |  |  |
| *Test Article* | CAP-002 | R5.57-SYN | CAP-002 | CAP-002 | R5.57-SYN | CAP-002 |
| *Dose (vg/kg)* | 1.80E+14 | 1.00E+14 | 1.00E+14 | 1.80E+14 | 1.00E+14 | 1.00E+14 |
| *Collection time* | 44 hours | 77 hours | 192 hours | 44 hours | 77 hours | 192 hours |
|---|---|---|---|---|---|---|
| Motor Cortex | 19.6 | 6.9 | 4.2 | 2.29E+04 | 2.70E+05 | 7.90E+05 |
| Temporal Cortex | 28.1 | 6.1 | 3.8 | 8.74E+04 | 3.10E+05 | 3.38E+05 |
| Caudate | 54.1 | 8.9 | 4.1 | 9.40E+04 | 2.94E+05 | 4.59E+05 |
| Thalamus | 59.0 | 6.5 | 4.2 | 7.71E+04 | 1.47E+06 | 2.30E+06 |
| Putamen | 21.3 | 11.0 | 7.7 | 5.74E+04 | 2.90E+05 | 4.03E+06 |
| Midbrain | 24.3 | 14.4 | 3.2 | 5.59E+04 | 1.53E+06 | 8.23E+05 |
| Pons | 37.2 | 11.4 | 4.8 | 8.68E+04 | 9.61E+05 | 3.78E+06 |
| Cerebellum | 11.3 | 1.4 | 0.6 | 4.43E+04 | 1.71E+05 | 1.73E+05 |
| Spinal cord Cervical | 124.5 | 3.3 | 2.1 | 8.55E+04 | 5.60E+05 | 1.60E+06 |
| Spinal cord Thoracic | 32.4 | 4.8 | 1.1 | 2.98E+05 | 6.98E+05 | 9.49E+05 |
| Spinal cord Lumbar | 22.7 | 6.4 | 2.1 | 1.97E+05 | 4.63E+05 | 4.58E+06 |
| Liver | 272.3 | 53.2 | 71.5 | 3.20E+08 | 5.50E+07 | 8.20E+04 |
| Heart | 410.2 | 86.3 | 3.4 | 6.00E+06 | 3.20E+05 | 1.60E+05 |
| Lung | 859.8 | 86.3 | 1.1 | 3.50E+05 | 2.20E+05 | 2.30E+03 |
| Kidney | 125.7 | 8.3 | 1.4 | 1.10E+04 | 7.70E+04 | 1.70E+03 |
| Spleen | 360.9 | 208 | 57.3 | 6.70E+03 | 7.50E+04 | 1.50E+03 |

*vg/dg = vector genomes per diploid genome*

A neuropathology assessment was conducted using H&E staining and CD31 immunohistochemistry that provided insights into post-capillary venule toxicity in autopsy samples from the participant in the CAP-002 trial.^10^ A distinct post-perfusion artifactual pattern was observed, characterized by vessels within enlarged Virchow-Robin spaces in the brains of R5.57-treated NHPs (**Figure 6A and B**). As all animals were transcardially perfused with saline under the same conditions prior to brain collection, this finding suggests vascular fragility in R5.57-treated animals. Intracellular analysis of CD31 immunostaining was variable across animals, and immunoreactivity differences resulting from peri-mortem conditions cannot be entirely excluded (**Figure 6C**). Endothelial morphology appeared thin and uniform across the circumference of vascular lumens; no evidence of pathology or reactivity was observed, including no nuclear enlargement, cellular clumping, or protrusion into the lumen as observed in the autopsy samples of the individual in the CAP-002 trial. Taken together, the clinical observations, MRI findings, and neuropathology results of this case study suggest a CAP-002/R5.57 dose-dependent adverse CNS profile characterized by focal edema, hypothermia, seizures, and vascular fragility.

**Figure 6.**
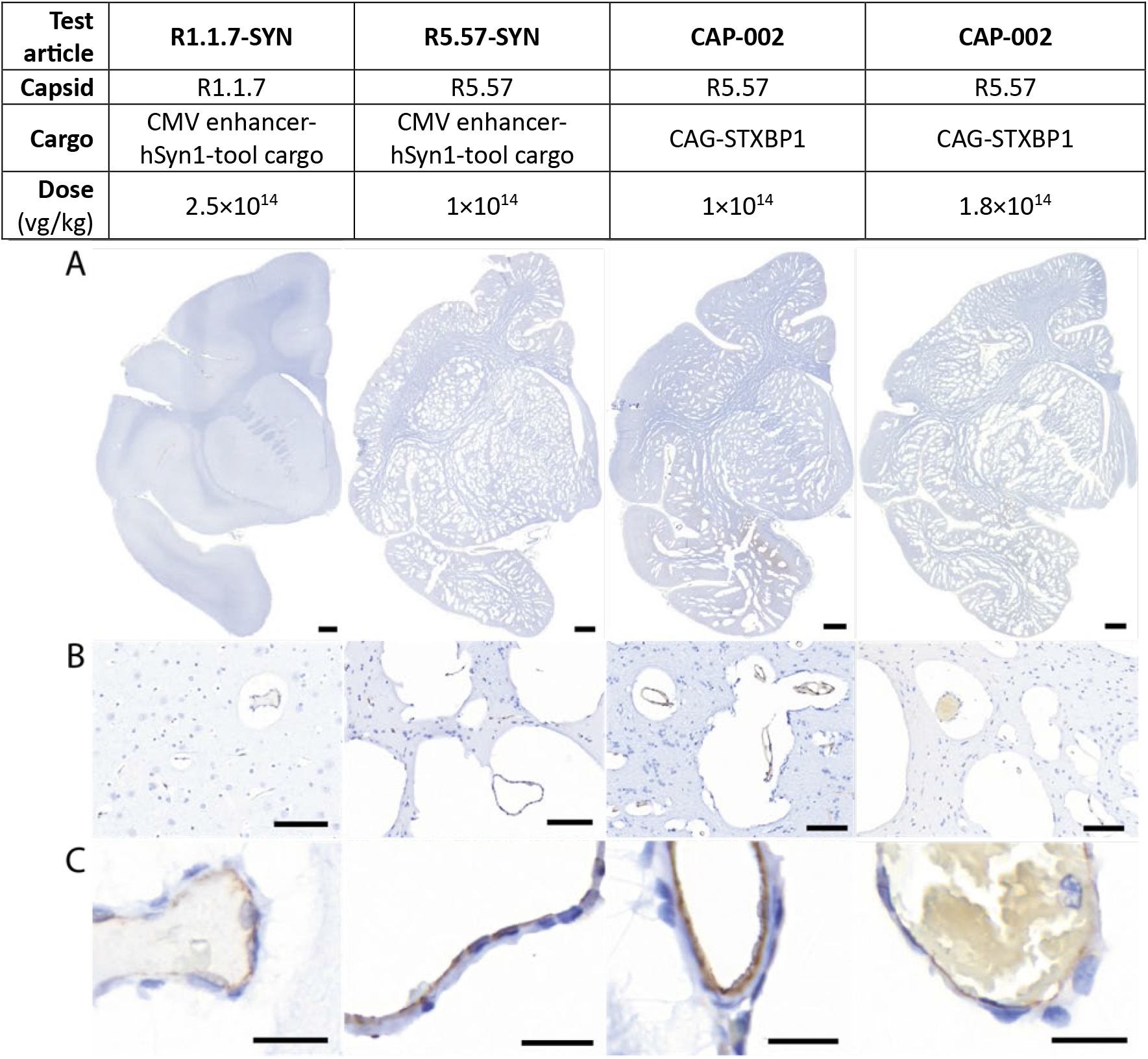
Neuropathology of whole-mount NHP brains after treatment, perfusion, and immunohistochemical staining for CD31. (**A**) Low-power micrographs of whole-brain sections at the level of the neostriatum from NHPs treated with R1.1.7-SYN at 2.5×10^14^ vg/kg, R5.57-SYN at 1×10^14^ vg/kg, CAP-002 at 1×10^14^ vg/kg, or CAP-002 at 1.8×10^14^ vg/kg. Scale bars = 2 mm. (**B**) Medium-power micrographs of treated NHPs demonstrating the presence of vessels within enlarged spaces. Scale bars = 100 μm. (**C**) High-power micrographs of treated NHPs showing relatively inconspicuous endothelial cells with variable CD31 staining. Scale bars = 20 μm.

## Discussion

Here, we report translational investigations following a fatal cerebral edema event after first-in-human administration of a BBB-crossing capsid in the CAP-002 trial. Our studies include post-fatality investigations in NHPs under previously untested dosing conditions and include studies in primary human brain endothelial cells, with the key goal of identifying clinical risk in future trials.

Nonhuman primates remain the principal large-animal model for IND-enabling safety assessments of systemically administered AAV vectors and are particularly important for CNS-directed products, providing safety, biodistribution, and dose-extrapolation data that cannot readily be obtained in rodents.^20, 21^ Accordingly, a rapidly fatal toxicity in the first human exposure after an otherwise unremarkable NHP toxicology program is highly unusual and raises concern about limitations of current preclinical models, particularly for capsids that engage novel mechanisms. The original IND-enabling NHP studies supported clinical advancement of CAP-002: with prophylactic dexamethasone, R5.57 produced no overt CNS toxicity at doses up to 7.4×10^13^ vg/kg. This dose was therefore considered the NOAEL, defined as the highest dose tested at which no treatment-related adverse effects were observed under the conditions of the study. Neuropathological findings, including cerebral edema, were not identified. Accordingly, our post-fatality translational NHP case study attempted to address this gap. In non-immunosuppressed animals, administration of CAP-002 at 1×10^14^ vg/kg, approximately 2.5-fold the clinical dose, produced focal cerebral edema by day 3. This occurred with vectors carrying either the clinical STXBP1 cassette or an unrelated reporter cassette, arguing against a transgene-, promoter-, or cargo-specific mechanism. At 1.8×10^14^ vg/kg, approximately 5-fold the clinical dose, a single non-immunosuppressed animal died approximately 44 hours after dosing, with post-mortem MRI showing diffuse cerebral edema. These findings may suggest the ability to observe the clinically relevant acute CNS phenotype in NHPs under conditions of substantially higher exposure without corticosteroid prophylaxis.

The respective contributions of dose and corticosteroid prophylaxis cannot be separated because both differed between the previous IND-enabling and our subsequent post-fatality studies. The data do not establish whether toxicity reflects a dose threshold, incomplete corticosteroid protection, or an interaction between these factors. They also do not establish a directly dose-equivalent relationship between NHPs and humans. Lastly, an ADAM15-independent, CNS-targeted capsid did not produce acute CNS toxicity up to 2.5×10^14^ vg/kg, suggesting R5.57 may have a unique safety profile. Taken together, testing up to a maximal feasible dose without prophylactic immunosuppression in future NHP safety and toxicology studies of CNS-targeted, IV-delivered capsids could be considered to assess potential CNS-related adverse events.

Studies in primary human brain endothelial cells provided complementary mechanistic evidence. Genome-containing R5.57 induced transcriptional signatures consistent with cellular stress, including activation of p53 and interferon-response pathways and downregulation of E2F targets and cell-cycle-associated genes. These effects were not observed with empty capsids and were substantially less pronounced with wild-type AAV9 at comparable doses. This pattern may support a genome-dependent response associated with high endothelial uptake, intracellular vector burden, and/or transduction rather than capsid exposure alone. The endothelial stress phenotype has parallels with high-dose systemic AAV hepatotoxicity, in which genome-containing vectors have been associated with endothelial injury, platelet sequestration, and barrier disruption.^16,22^ ADAM15 is highly expressed in endothelial cells and has roles in vascular permeability, leukocyte adhesion, transendothelial migration, and cytokine or adhesion-molecule shedding.^23,24^ Thus, R5.57 engagement could affect endothelial function through receptor-associated effects, high transduction magnitude, or both.

Limitations of our work include the small number of NHPs in the post-fatality study and the unobserved death of the animal receiving 1.8×10^14^ vg/kg, which limited assessment of injury evolution. Toxicity occurred only at doses substantially above the clinical dose, and higher doses were not evaluated with immunosuppression. Therefore, it remains unknown whether the fatal clinical event and edema observed in highly dosed NHPs share an identical mechanism.

In summary, we report a post-fatality, translational investigation of potential mechanisms following first-in-human administration of CAP-002 resulting in fatal cerebral edema. While original IND-enabling NHP studies did not identify CNS toxicity under the dose and corticosteroid conditions evaluated before clinical dosing, our post-fatality studies partially reproduced cerebral edema in NHPs at substantially higher doses without corticosteroid prophylaxis and identified a genome-dependent stress response in primary human brain endothelial cells after R5.57 administration. Importantly, these results also corroborate findings of brain endothelial cell injury reported in investigation of autopsy samples from the CAP-002 trial.^10^ The lack of similar CNS findings from administration of an ADAM-15-independent capsid up to an even higher dose of 2.5×10^14^ vg/kg may suggest that R5.57’s risk profile cannot be generalized to other engineered capsids. Even though the underlying cause of the CAP-002 fatality remains uncertain, our results provide a roadmap for de-risking BBB-crossing capsids in future preclinical and clinical settings.

## Materials and Methods

### CHO-K1 overexpression assay

CHO-K1 cells (ATCC/CCL-61) were seeded into 96-well plates at a density of 3×10^3^ cells per well. Cells were cultured with complete media and underwent lipofectamine LTX reverse transfection with an expression plasmid for either human ADAM15 (UniProt ID Q13444), cynomolgus macaque ADAM15 (UniProt ID A0A2K5VK55), murine ADAM15 (UniProt ID O88839, human CD86 (UniProt ID P42081), human CBLN1 (UniProt ID P23435) or ADAM15 chimeric variants [200ng DNA/well]. AAVR was used as a positive control and cells subjected to lipofectamine, but no plasmid DNA, were used as a negative control. For comparison of receptors identified in the Retrogenix screening, cells were then transduced at 24 hours post-transfection with R5.57 packaging a GFP cargo at a dose of 3×10^5^ (low), 1.2×10^6^ (medium), or 6×10^6^ (high) vg/cell. For comparison of ADAM15 human and macaque orthologs, cells were transduced at 24 hours post-transfection with R5.57 packaging a GFP cargo at a dose range of 1×10^4^ to 1×10^7^ vg/cell. For comparison of ADAM15 chimeric variants (human and mouse), cells were transduced at 24 hours post-transfection with R5.57 packaging a GFP cargo at a dose of 3×10^5^ vg/cell. In all experiments, transduction was measured 48 hours later via fluorescence from the GFP cargo using an Incucyte live-cell analysis system (Sartorius). Relative GFP fluorescence was measured as percent GFP positivity represented by GFP area divided by total imaging area.

### Primary endothelial cell culture

Human brain microvascular endothelial cells (HBMVEC) from iXCells Biotechnologies were used for transcriptomic analyses. Cells at passage 3 were plated in 24-well plates at a density of 1×10^4^ cells/cm^2^. Cells were dosed at a multiplicity of infection (MOI) of 1×10^6^ vg/cell along with a null control. Test articles included R5.57 and AAV9 capsids containing either a cargo with the CAG promoter, a CMV enhancer-hSyn1 promoter, a stuffer promoter where no expression was expected, or no ssDNA cargo (empty capsid). Cells were collected 48 hours post-dosing, followed by RNA isolation and bulk RNA sequencing. Bulk RNA-seq data was generated by Plasmidsaurus. FastQ generation and demultiplexing were performed with BCL Convert v4.3.6 and fqtk v0.3.1. Subsequently, read-filtering was done using FastP v0.24.0, consisting of poly-X tail trimming, e’ quality-based tail trimming, a minimum Phred quality score of 15, and a minimum length requirement of 50 bp. Alignment was performed to the human reference genome (GRCh38, Ensembl release 114) using STAR aligner v2.7.11 with non-canonical splice junction removal and output of unmapped reads. Coordinate sortings of BAM files was done using samtools v1.22.1. UMI based de-duplication to enable the removal of PCR and optical duplicates was performed using UMICollapse v1.1.0. Mapping QC: Alignment quality metrics, strand specificity, and read distribution across genomic features was assessed using RSeQC v5.0.4 and Qualimap v2.3. A comprehensive QC report was generated using MultiQC v1.32. Gene-expression quantification was performed using featureCounts (subread package v2.1.1). Following the generation of count matrix, genes were trimmed to ensure counts are greater than or equal to 10 read counts across all samples. Differential expression analysis was performed using python package PyDESeq2 (v0.5.2). Gene set enrichment analysis was done with gseapy (v1.1.10) and Molecular Signatures Database (MSigDB) Hallmark Gene Set from 2020. Gene set enrichment analysis was performed with 1000 permutations. The number of differentially expressed genes was reported as genes with an absolute value of log2(Fold Change) > 0.585, equivalent to a 1.5× difference, and padj < 0.05, where padj is the p-value corrected for multiple testing using the Benjamini-Hochberg (BH) method.

### Mouse studies

All mouse studies were conducted at an AAALAC accredited testing facility according to IACUC guidelines under an approved protocol.

ADAM15KI mice were purchased from Biocytogen (B-hADAM15, 111415) to assess the ADAM15-mediated transduction profile of R5.57. One group of wild type (WT) C57BL/6N mice (Jackson Laboratory, 005304) were used as a control. Mice (aged 4-6 weeks of age at the time of dosing; n=2 males and 2 females per group) received a single retroorbital sinus injection of R5.57 packaging a H2B-HA reporter cargo at a dose of 2.5×10^10^, 1×10^11^, or 4×10^11^ vg/mouse. The WT group was administered R5.57 at a dose of 4×10^11^ vg/mouse. Three weeks after AAV administration, mice were euthanized. The brain was divided in half with one hemibrain undergoing standard formalin fixation with paraffin embedding for subsequent histological analyses. The other hemibrain was divided into three sections (anterior, posterior, and cerebellum) prior to flash freezing for subsequent biodistribution analysis. Balb/c mice (Hilltop Lab Animals; aged 4-6 weeks of age at the time of first dosing; n=2 males and 2 females per group) were used to assess the biodistribution profile of R5.57 after BBB expression of human or macaque ADAM15. Two test articles were systemically administered via the retroorbital sinus to each mouse. The first test article consisted of an AAV2-based endothelial targeting capsid (BR1) containing a ssDNA cargo coding for expression of either the human or cynomolgus macaque ADAM15 homolog (BR1-hADAM15 and BR1-cADAM15, respectively) at a dose of 3×10^11^ vg/mouse. Twenty-one days after dosing the first test article, the second test article, R5.57 carrying the H2B-HA reporter cargo, was administered via the retroorbital sinus at a dose of 4×10^11^ vg/mouse. After an additional 21 days, mice were euthanized. The brain was divided in half with one hemibrain undergoing standard formalin fixation with paraffin embedding for subsequent histological analyses. The other hemibrain was divided into three sections (anterior, posterior, and cerebellum) prior to flash freezing for subsequent biodistribution analysis.

For measurement of transgene expression, RNA was extracted from the anterior hemibrain of each mouse using bead-based homogenization (OMNI Bead Ruptor) and a Maxwell HT simplyRNA kit (KingFisher Apex). After DNase I treatment and clean-up and concentration of the RNA using Zymo buffers, the concentration and integrity of the RNA samples were measured using the Agilent 4200 TapeStation. RNA samples were then normalized to a concentration of 100 ng/μL and subjected to reverse transcription and cDNA synthesis. Lastly, primers generated against the WPRE sequence ((WPRE-F: tgctattgcttcccgtatgg; WPRE-R: gaaaggagctgacaggtgg) of the cargo and qPCR (QuantStudio 7 Pro, Applied Biosystems) were used to quantify the number of transcript copies per μg of RNA.

For immunofluorescent histology, mouse hemibrains were sectioned in the sagittal plane at a 5-micron thickness and mounted onto glass slides. After deparaffinization and blocking, tissue was incubated in a primary rabbit anti-HA antibody (Cell Signaling, 3724) at a 1:500 dilution followed by incubation with a donkey anti-rabbit Alexa Fluor 647 secondary antibody (Abcam, ab150063) at a 1:500 dilution. For NeuN immunostaining, a primary guinea pig anti-NeuN antibody (Synaptic Systems, 266 044) at a 1:500 dilution and a donkey anti-guinea pig Alexa Fluor 488 secondary antibody (Jackson ImmunoResearch Labs, 706-545-148) at a 1:500 dilution were used. Processed slides were coverslipped using Fluoromount G with DAPI. Once dried, slides were imaged using a Zeiss Axioscan.

### NHP case study

The NHP study was conducted at an AAALAC accredited testing facility under an IACUC approved protocol.

Four AAV9 nAb seronegative cynomolgus macaques of Mauritian origin (*Macaca fascicularis*; males, 2-3 years of age) were enrolled in the study. On the day of dosing animals received one of three test articles intravenously (peripheral vein) as a slow infusion over 30 minutes. CAP-002, from the same GMP lot used in the clinical trial, was administered at either 1×10^14^ (n=1) or 1.8×10^14^ (n=1) vg/kg. A third animal received R5.57 carrying a tool cargo under a CMV enhancer-hSyn1 promoter at 1×10^14^ vg/kg. A fourth animal received R1.1.7 carrying a tool cargo under a CMV enhancer-hSyn1 promoter at 2.5×10^14^ vg/kg.

In-life assessments included daily clinical observations, body weight measurements, monitoring body temperature (scheduled for first 7 days after dosing) and MRI. Blood was collected for clinical pathology, coagulation analysis, cytokine or complement analyses at baseline, Day 1, Day 2, Day 4 and Day 7 (when applicable). At necropsy, after saline perfusion, tissues were collected for biodistribution measurements and histopathology. MRI (without contrast) was performed at baseline and following test article administration (Study Day 1 or 3) and postmortem (Day 2) in the animal found dead. The animals were sedated and maintained on isoflurane anesthesia and imaged using the Siemens 1.5T MRI Scanner (Model: Avanto), on software version VD13. Anesthetized macaques were placed in the MRI scanner in dorsal recumbency. The head was placed in the fixation frame, and the appropriate coil was secured for image localization. MRI sequences that were thin cut axial T2-FLAIR and DWI (diffusion-weighted imaging), T1W (3D MPRage) and T2W axial without contrast were obtained. MRI scans were interpreted by a board-certified radiologist.

For cytokine measurements, serum samples were assessed using the LEGENDplex NHP Inflammation Panel (Biolegend, 740332). For measurements of complement levels (C3a and C4c), serum samples were assessed using Human C3a (Invitrogen, BMS2089) and Human C4c (Invitrogen, EH58RB) ELISA kits. For biodistribution analyses, DNA and RNA were extracted using Qiagen DNeasy Blood & Tissue (69506) and RNeasy Plus Universal Mini (73404) kits, respectively, per manufacturer instructions. DNA and RNA concentration and integrity were determined with an Agilent 4200 TapeStation. Vector copy number and number of RNA transgene copies per μg of RNA were quantified using ddPCR with primers against WPRE (WPRE-F: tgctattgcttcccgtatgg; WPRE-R: gaaaggagctgacaggtgg). For histopathology, tissue sections underwent standard FFPE processing followed by H&E staining and CD31 (Cell Signaling, #95462) chromogenic immunostaining. Slides were interpreted by a board-certified veterinary pathologist.

## Acknowledgements

The authors would like to thank R.J. Blackburn, Kevin Chu, Kaci Crawford, Matthew Cummings, Varun Gejji, Nicole Grepo, Sara Jabalameli, Alicia Mace, Loren Padilla, Jenna Rodden, Celeste Stephany, and Amanda Woodbury for their support in this investigation.

## Author contributions

K.M. roles: conceptualization, investigation, data curation, formal analysis, writing – original draft; D.C. roles: data curation, visualization, formal analysis, writing – review & editing; D.G. roles: conceptualization, investigation, data curation, formal analysis, visualization; X.S. roles: conceptualization, investigation, data curation, formal analysis, visualization; S.G. roles: conceptualization, investigation, data curation, formal analysis, visualization; J.M. roles: data curation, visualization, writing – review & editing; R.R. roles: investigation, data curation, formal analysis; J.W. roles: investigation, data curation, formal analysis; L.S. roles: investigation, data curation, formal analysis; S.W. roles: conceptualization, investigation; A.L. roles: conceptualization, investigation; A.K. roles: conceptualization, investigation; M.B. roles: investigation, writing – review & editing; I.H. roles: writing – review & editing; N.F. roles: conceptualization, supervision, writing – original draft.

