## Supplemental material for "Translational Post-Fatality Evaluation of Novel CNS Gene Therapy Risk for CAP-002"

#### Figure S1. Confirmation of ADAM15 as novel R5.57 receptor

**(A)** CHO-K1 cells were reverse transfected with human isoforms of either ADAM15, CD86, or CBLN1 using lipofectamine and then transduced with R5.57 packaging a GFP cargo at a dose of 3E5 (low), 1.2E6 (medium), or 6E6 (high) vg/cell. The relative GFP fluorescence (%) was measured 48 hours after transduction. Cells subjected to lipofectamine, but no plasmid DNA, were used as a negative control (LTX control). Cells transfected with AAVR, a known AAV9-based receptor, were included as a positive control. Data from three replicates per condition are shown as the mean ± standard deviation.

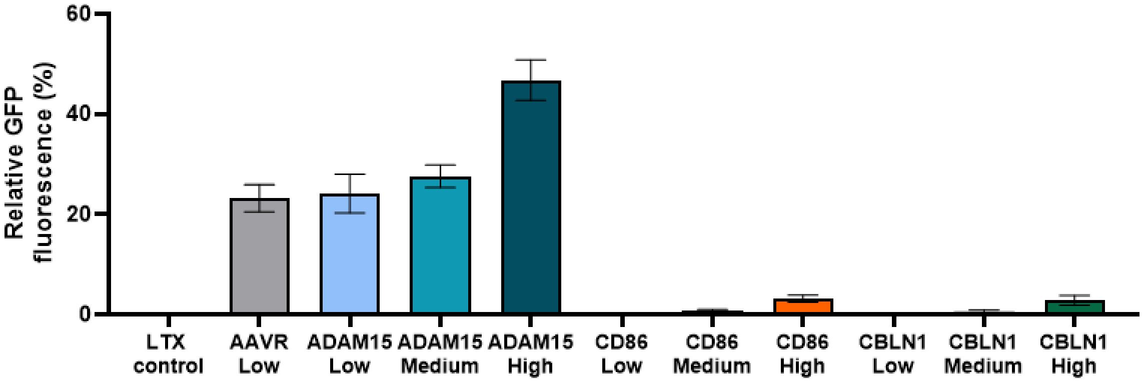


**(B)** Targeted siRNA was used to knock down ADAM15 or AAVR expression in HEK293T cells, followed by transduction with either AAV9 or R5.57 packaging a GFP cargo at a dose of 1E5 vg/cell. The relative GFP fluorescence (%) was measured 48 hours after transduction. A non-functional siRNA (Scramble) was used as a negative control. Data from three replicates per condition are shown as the mean ± standard deviation.

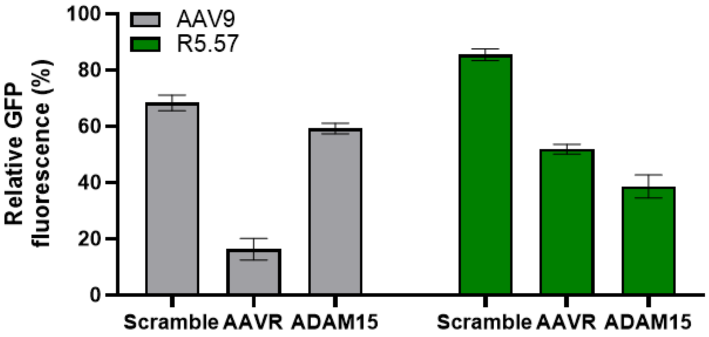

**Figure S2. Representative sensorgrams from a BLI assessment of the avidity of R5.57 (analyte) and human and cynomolgus macaque isoforms of ADAM15 (ligand) binding, with apparent equilibrium dissociation constant (KD) reported at both ligand densities.**

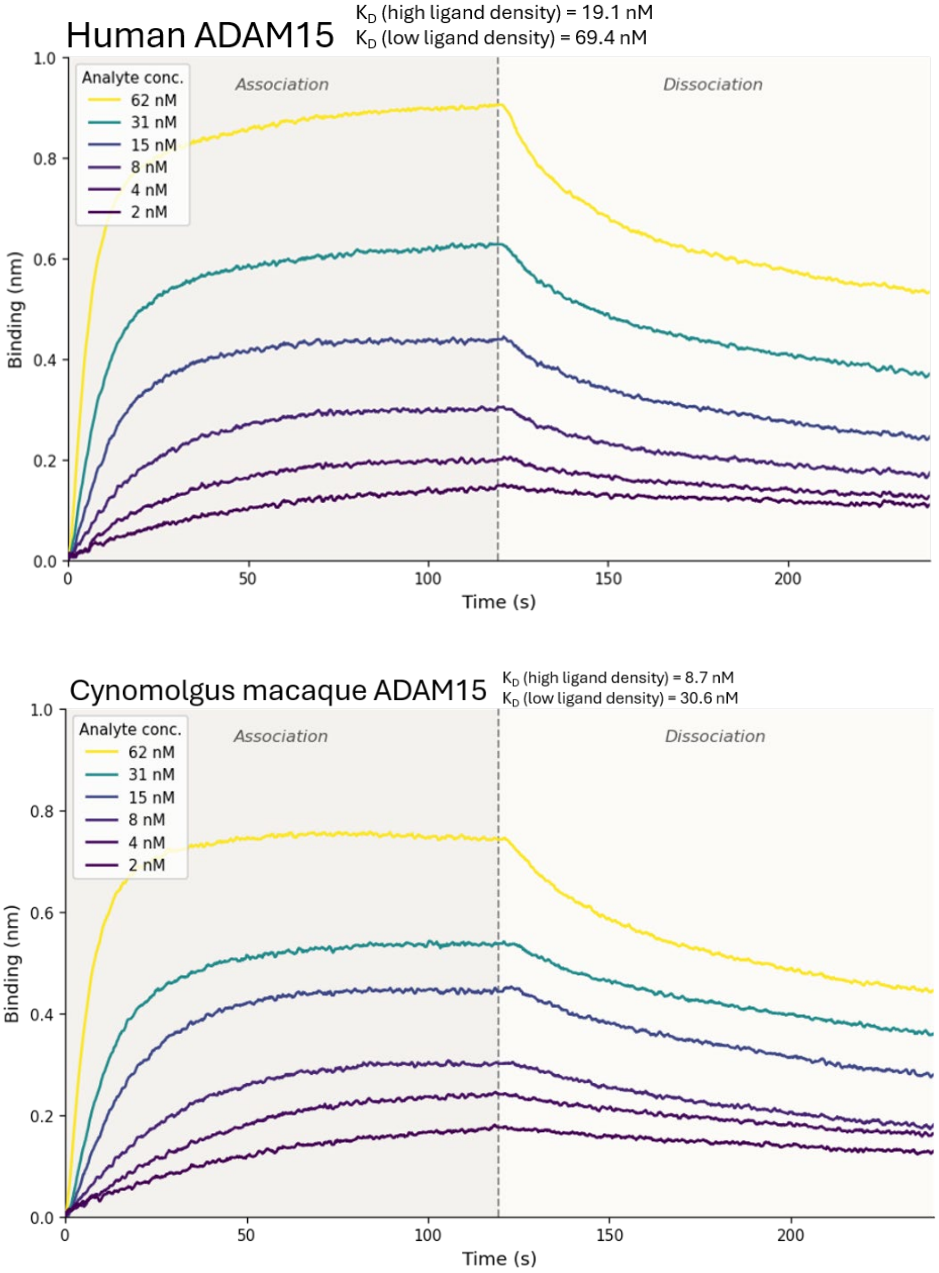

**Figure S3. Post-mortem MRI of NHP dosed with $1.8×10^{14}$ vg/kg CAP-002**
Compared to baseline **(A)**, diffuse cerebral edema was observed post-mortem **(B)**. Given the lack of a post-mortem control image, the unknown impact of the post-mortem interval prohibits interpretation of this finding.

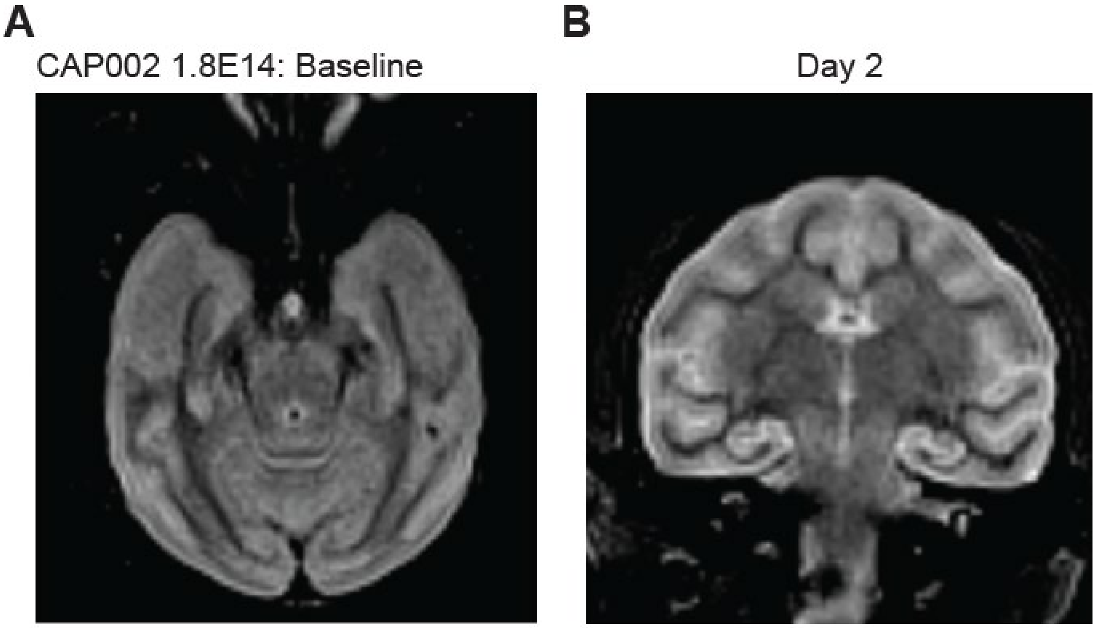

### Table S1. Results from Retrogenix library and confirmation screens of R5.57

| Gene ID | Unique clone number | Protein Name | UniProt ID | Library Screen | | Confirmation Screen | | Comments |
| --- | --- | --- | --- | --- | --- | --- | --- | --- |
| | | | | Rep 1 | Rep 2 | Rep 1 | Rep 2 | |
| CD86 | 0071 | T-lymphocyte activation antigen CD86 | P42081-1 | medium | weak | weak | weak | 329aa, isoform 1, single-pass type I membrane protein |
| CD86 | 1297 | T-lymphocyte activation antigen CD86 | P42081-3 | weak/med | weak | weak | weak | 323aa, isoform 2, single-pass type I membrane protein |
| ADAM15 | 1856 | Disintegrin and metalloproteinase domain-containing protein 15 | Q13444-2 | strong | strong | weak/med | weak/med | 814aa, isoform 2, single-pass type I membrane protein |
| ADAM15 | 2891 | Disintegrin and metalloproteinase domain-containing protein 15 | Q13444-1 | med/strong | med | weak | weak | 863aa, isoform 1, single-pass type I membrane protein |
| CBLN1 | 4228 | Cerebellin-1 | P23435-1 | weak | very weak | weak | very weak | 193aa, single form, tethered secreted |

### Table S2. List of mutation variants created for identification of the R5.57 binding domain in ADAM15

| *Variants designed to determine binding domain (set of 4 each in both human and murine ADAM15)* | | |
| --- | --- | --- |
| **Variant** | **Domain** | **Amino acids included** |
| Variant A | Pro-domain | human and murine: 13-166 |
| Variant B | Flexible domain | human: 172-205; murine: 172-206 |
| Variant C | Metalloproteinase domain | human: 211-408; murine: 212-409 |
| Variant D | Disintegrin-like and EGF-like domains | human: 414-680; murine: 415-681 |
| *Variants designed to assess minimal binding domain (human mutations on the murine ADAM15 template)* | | |
| **Variant** | **Function** | **Amino acids included** |
| Variant 1 | Test clustered mutations | N224H, V227A, R228Q, P231R, Q235H, H269R, N270D, I272V, M274I, S276P, L281T, D283E, R287H, T291A, D292H, V307G |
| Variant 2 | Test dispersed mutations | I215T, A243V, Q252R, M314T, S361L, H364N, S376T, Q397R, E405D |
| Variant 3 | Unique residues within 7 Å of AA230. | N224H, V227A, R228Q, P231R, Q235H |
| Variant 4 | Unique residues within 7 Å of AA269. | N224H, H269R, N270D, I272V, M274I |
| Variant 5 | Unique residues within 7 Å of AA286. | I272V, L281T, D283E, R287H, T291A, D292H |
| Variant 6 | Unique residues within 12 Å of AA291. | H269R, N270D, I272V, L281T, D283E, R287H, T291A, D292H |
| Variant 7 | Unique residues within 12 Å of AA223. | N224H, V227A, R228Q, P231R, Q235H, H269R, N270D, I272V, M274I, S276P |
| *Variants designed to assess minimal binding domain (murine mutations on the human ADAM15 template)* | | |
| **Variant** | **Function** | **Amino acids included** |
| Variant 1 | Test clustered mutations | H223N, A226V, Q227R, R230P, H234Q, R268H, D269N, V271I, I273M, P275S, T280L, E282D, H286R, A290T, H291D, G306V |
| Variant 2 | Test dispersed mutations | T214I, V242A, R251Q, T313M, L360S, N363H, T375S, R396Q, D404E |
| Variant 3 | Unique residues within 7 Å of AA230. | H223N, A226V, Q227R, R230P, H234Q |
| Variant 4 | Unique residues within 7 Å of AA269. | H223N, R268H, D269N, V271I, I273M |
| Variant 5 | Unique residues within 7 Å of AA286. | V271I, T280L, E282D, H286R, A290T, H291D |
| Variant 6 | Unique residues within 12 Å of AA291. | R268H, D269N, V271I, T280L, E282D, H286R, A290T, H291D |
| Variant 7 | Unique residues within 12 Å of AA223. | H223N, A226V, Q227R, R230P, H234Q, R268H, D269N, V271I, I273M, P275S |

Amino acids were exchanged between human and murine homologs to knock-out binding in human ADAM15 with murine mutations and confer binding to murine ADAM15 with human mutations.

**Table S3. Clinical chemistry, hematology, coagulation, cytokine, and complement analyses in blood samples collected from NHPs**

| | CAP-002, 1.8E14 vg/kg | | CAP-002, 1E14 vg/kg | | | | | R5.57-Syn1, 1E14 vg/kg | | | |
|---|---|---|---|---|---|---|---|---|---|---|---|
| **Metric** | **Day 0 Pre-Dose** | **Day 1** | **Day 0 Pre-Dose** | **Day 1** | **Day 2** | **Day 4** | **Day 7** | **Day 0 Pre-Dose** | **Day 1** | **Day 2** | **Day 3 (Terminal)** |
| *Clinical chemistry (fold change from baseline)* | | | | | | | | | | | |
| TOTAL PROTEIN | 1.0 | 0.9 | 1.0 | 1.0 | 0.9 | 0.9 | 0.8 | 1.0 | 1.0 | 0.9 | 0.9 |
| ALBUMIN | 1.0 | 1.0 | 1.0 | 1.0 | 0.9 | 0.9 | 0.8 | 1.0 | 1.0 | 0.9 | 0.9 |
| GLOBULIN | 1.0 | 0.9 | 1.0 | 1.0 | 1.0 | 0.9 | 0.9 | 1.0 | 1.0 | 1.0 | 0.9 |
| A/G RATIO | 1.0 | 1.1 | 1.0 | 1.0 | 0.9 | 1.0 | 0.9 | 1.0 | 0.9 | 0.9 | 1.0 |
| AST (SGOT) | 1.0 | 26.3 | 1.0 | 2.4 | 50.7 | 2.3 | 1.6 | 1.0 | 1.7 | 29.3 | 17.1 |
| ALT (SGPT) | 1.0 | 15.4 | 1.0 | 1.8 | 25.2 | 11.5 | 6.1 | 1.0 | 1.4 | N.T. | 14.3 |
| ALK PHOS | 1.0 | 0.9 | 1.0 | 1.0 | 1.1 | 0.9 | 0.6 | 1.0 | 1.1 | 1.2 | 1.4 |
| GGT | 1.0 | 1.0 | 1.0 | 0.6 | 1.1 | 0.8 | 0.7 | 1.0 | 1.0 | 1.1 | 1.1 |
| T. BILIRUBIN | 1.0 | 1.5 | 1.0 | 1.0 | 2.0 | 1.0 | 1.0 | 1.0 | 1.0 | 1.5 | 4.5 |
| BUN | 1.0 | 1.1 | 1.0 | 0.7 | 0.8 | 0.6 | 0.9 | 1.0 | 0.7 | 1.0 | 1.3 |
| CREATININE | 1.0 | 0.7 | 1.0 | 1.0 | 1.0 | 1.0 | 0.6 | 1.0 | 1.2 | 1.4 | 2.2 |
| SDMA | 1.0 | 0.7 | 1.0 | 1.0 | 0.7 | 1.0 | 0.6 | 1.0 | 1.0 | 0.7 | 1.4 |
| BUN/CREAT RATIO | 1.0 | 1.6 | 1.0 | 0.7 | 0.8 | 0.6 | 1.6 | 1.0 | 0.6 | 0.7 | 0.6 |
| PHOSPHORUS | 1.0 | 0.8 | 1.0 | 1.0 | 1.3 | 1.0 | 0.8 | 1.0 | 1.0 | 1.3 | 3.3 |
| GLUCOSE | 1.0 | 0.8 | 1.0 | 1.1 | 1.0 | 1.0 | 0.8 | 1.0 | 0.9 | 0.7 | 0.1 |
| CALCIUM | 1.0 | 0.9 | 1.0 | 1.0 | 0.9 | 0.9 | 0.9 | 1.0 | 1.0 | 0.9 | 0.8 |
| MAGNESIUM | 1.0 | 1.0 | 1.0 | 1.0 | 1.1 | 1.3 | 1.0 | 1.0 | 0.9 | 1.1 | 1.8 |
| SODIUM | 1.0 | 1.0 | 1.0 | 1.0 | 1.0 | 1.0 | 1.0 | 1.0 | 1.0 | 1.0 | 0.9 |
| POTASSIUM | 1.0 | 0.9 | 1.0 | 1.0 | 1.0 | 1.1 | 1.0 | 1.0 | 0.9 | 1.1 | 1.5 |
| NA/K RATIO | 1.0 | 1.1 | 1.0 | 1.0 | 1.0 | 0.9 | 1.0 | 1.0 | 1.1 | 0.9 | 0.6 |
| CHLORIDE | 1.0 | 1.0 | 1.0 | 1.0 | 1.0 | 1.0 | 1.0 | 1.0 | 1.0 | 1.0 | 0.9 |
| CHOLESTEROL | 1.0 | 0.8 | 1.0 | 1.0 | 1.1 | 1.1 | 0.9 | 1.0 | 1.0 | 1.0 | 0.7 |
| TRIGLYCERIDE | 1.0 | 0.7 | 1.0 | 0.8 | 0.4 | 0.7 | 0.5 | 1.0 | 0.7 | 0.4 | 1.9 |
| AMYLASE | 1.0 | 0.9 | 1.0 | 0.9 | 0.8 | 1.0 | 1.0 | 1.0 | 1.0 | 1.4 | 1.0 |
| PrecisionPSL | 1.0 | 0.9 | 1.0 | 0.6 | 0.6 | 0.5 | 0.7 | 1.0 | 1.0 | 1.0 | 1.2 |
| CPK | 1.0 | 3.1 | 1.0 | 1.0 | 2.1 | 3.4 | 0.5 | 1.0 | 0.5 | 1.7 | 12.8 |
| *Hematology (fold change from baseline)* | | | | | | | | | | | |
| WBC | 1.0 | 0.8 | 1.0 | 0.6 | 0.2 | 0.5 | 0.6 | 1.0 | 0.7 | 0.4 | 1.5 |
| RBC | 1.0 | 1.1 | 1.0 | 1.0 | 1.1 | 1.0 | 0.9 | 1.0 | 1.0 | 1.1 | 1.2 |
| HGB | 1.0 | 1.0 | 1.0 | 1.0 | 1.1 | 1.0 | 0.9 | 1.0 | 1.0 | 0.4 | 1.3 |
| HCT | 1.0 | 1.0 | 1.0 | 1.0 | 1.0 | 1.0 | 1.0 | 1.0 | 1.0 | 1.1 | 1.2 |
| MCV | 1.0 | 1.0 | 1.0 | 1.0 | 1.0 | 1.0 | 1.0 | 1.0 | 1.0 | 1.0 | 1.0 |
| MCH | 1.0 | 0.9 | 1.0 | 1.0 | 1.0 | 1.0 | 1.0 | 1.0 | 1.0 | 0.4 | 1.0 |
| MCHC | 1.0 | 0.9 | 1.0 | 1.0 | 1.1 | 1.0 | 1.0 | 1.0 | 1.0 | 0.4 | 1.0 |
| Platelet Count | 1.0 | 0.8 | 1.0 | 1.0 | 0.9 | 0.7 | 0.9 | 1.0 | 1.1 | 0.6 | 0.3 |
| Neutrophils | 1.0 | 2.0 | 1.0 | 0.8 | 0.8 | 0.6 | 0.8 | 1.0 | 0.8 | 1.0 | 1.4 |
| Lymphocytes | 1.0 | 0.6 | 1.0 | 1.6 | 1.7 | 2.1 | 1.6 | 1.0 | 1.2 | 0.8 | 0.4 |
| Monocytes | 1.0 | 1.0 | 1.0 | 1.3 | 1.7 | 3.7 | 2.0 | 1.0 | 1.3 | 3.0 | 3.7 |
| Eosinophils | 1.0 | 0.5 | 1.0 | 1.0 | 1.0 | 0.0 | 2.0 | 1.0 | 1.0 | 1.0 | 0.0 |
| Absolute Neutrophils | 1.0 | 1.6 | 1.0 | 0.5 | 0.2 | 0.3 | 0.5 | 1.0 | 0.6 | 0.5 | 2.2 |
| Absolute Lymphocytes | 1.0 | 0.5 | 1.0 | 0.9 | 0.4 | 1.0 | 0.9 | 1.0 | 0.8 | 0.4 | 0.7 |
| Absolute Monocytes | 1.0 | 0.8 | 1.0 | 0.8 | 0.4 | 1.8 | 1.2 | 1.0 | 0.9 | 1.3 | 5.6 |
| Absolute Eosinophils | 1.0 | 0.4 | 1.0 | 0.6 | 0.2 | 0.0 | 1.2 | 1.0 | 0.7 | 0.4 | 0.0 |
| *Coagulation (fold change from baseline)* | | | | | | | | | | | |
| PROTHROMBIN TIME | 1.0 | 1.4 | 1.0 | 1.1 | 1.4 | 1.1 | 1.1 | 1.0 | 1.2 | 1.3 | 1.6 |
| APTT | 1.0 | 1.1 | 1.0 | 1.0 | 1.3 | 1.2 | 1.0 | 1.0 | 1.1 | 1.2 | 2.0 |
| D-DIMER | 1.0 | 0.8 | 1.0 | 4.2 | 19.5 | 2.3 | 1.9 | 1.0 | 1.1 | 5.4 | 2.7 |
| Reticulocyte Total | 1.0 | 1.3 | 1.0 | 5.5 | 4.0 | 2.0 | 6.5 | 1.0 | 0.3 | 0.5 | 0.9 |
| Absolute Reticulocytes | 1.0 | 1.3 | 1.0 | 5.7 | 4.6 | 2.1 | 6.3 | 1.0 | 0.3 | 0.5 | 1.0 |
| *Cytokines (fold change from baseline)* | | | | | | | | | | | |
| IL-6 | 1.0 | BLOQ | 1.0 | BLOQ | BLOQ | 0.88 | 0.88 | 1.0 | 0.88 | BLOQ | **17.02** |
| IL-10 | 1.0 | 1.7 | 1.0 | BLOQ | BLOQ | BLOQ | BLOQ | 1.0 | BLOQ | BLOQ | 1.09 |
| IP-10 | 1.0 | **13.08** | 1.0 | **2.27** | **3.2** | 0.83 | **2.29** | 1.0 | 0.76 | **3.65** | 0.87 |
| IL-1β | 1.0 | BLOQ | 1.0 | BLOQ | BLOQ | BLOQ | BLOQ | 1.0 | **2.4** | 1.01 | 0.88 |
| IL-12p40 | 1.0 | 0.73 | 1.0 | **10.23** | **10.03** | 0.89 | 1.34 | 1.0 | 1.1 | 0.84 | 0.56 |
| IL-17A | 1.0 | BLOQ | 1.0 | BLOQ | BLOQ | BLOQ | BLOQ | 1.0 | BLOQ | BLOQ | BLOQ |
| IFN-β | 1.0 | 1.55 | 1.0 | **2.6** | 1.95 | 0.98 | 1.24 | 1.0 | **8.38** | 1.1 | 1.11 |
| IL-23 | 1.0 | 0.95 | 1.0 | **0.47** | 0.66 | 0.91 | 1.01 | 1.0 | 1 | 0.93 | **0.46** |
| TNF-α | 1.0 | BLOQ | 1.0 | **8.94** | **7.6** | 0.96 | 1.5 | 1.0 | 0.95 | 0.84 | 0.78 |
| IFN-γ | 1.0 | 0.75 | 1.0 | 0.81 | 0.73 | 1.15 | 1.11 | 1.0 | **7.07** | 0.83 | 0.63 |
| GM-CSF | 1.0 | BLOQ | 1.0 | BLOQ | BLOQ | BLOQ | BLOQ | 1.0 | BLOQ | BLOQ | BLOQ |
| IL-8 | 1.0 | 0.77 | 1.0 | **0.09** | **0.21** | 0.95 | 1.03 | 1.0 | **0.31** | 0.8 | **0.16** |
| MCP-1 | 1.0 | **5.08** | 1.0 | 0.66 | 0.62 | 0.59 | 0.58 | 1.0 | **0.47** | **2.51** | **2.24** |
| *Complement (fold change from baseline)* | | | | | | | | | | | |
| Delta C3a | 1.0 | 1.51 | 1.0 | 0.91 | 0.76 | 0.89 | 1.17 | 1.0 | 1.07 | 0.72 | 0.61 |
| Delta C4c | 1.0 | 0.66 | 1.0 | 1.02 | 0.6 | 0.59 | 0.67 | 1.0 | 0.92 | 0.85 | 0.52 |

N.T. = Not tested due to technical error; BLOQ = below the limit of quantification

For cytokine and complement data, a fold change greater than 2 is considered an increase baseline, and a fold change less than 0.5 is a decrease over baseline based on assay sensitivity (refected with bold text).
